# Protein language model enables metagenomic-scale reconstruction of viral structural evolution

**DOI:** 10.64898/2026.12.16.774483

**Authors:** Dongwook Kim, Finn Weikert, Chantal Hulo, Philippe Le Mercier, Christophe Dessimoz, David Moi

## Abstract

Structural phylogenetics promises to resolve deeper evolutionary relationships across the vast, rapidly evolving virosphere, but viral proteins are underrepresented in existing sequence-to-structure inference models. We introduce ESM3Di, a framework for fine-tuning ESM protein language models on specialized datasets to predict Foldseek 3Di structural representations. Combined with a novel phylogenetic pipeline, ESM3Di enables more accurate end-to-end reconstruction of viral structural evolution at metagenomic scale. ESM3Di is freely available at https://github.com/dessimozlab/esm3di.

## Main

Phylogenetics is central to understanding viral evolution and transmission, yet rapid sequence divergence complicates evolutionary inference, taxonomic classification and the functional identification of viral proteins. Viruses have multiple evolutionary origins and are classified into distinct realms based on conserved hallmark proteins involved in replication or virion formation^1^. Nevertheless, distantly related viruses can retain similar protein folds even when sequence similarity is difficult to detect. For many newly sequenced viruses, including understudied members of viral families prioritized for pandemic preparedness^2^, structural relationships remain unresolved despite advances in structure prediction. Characterizing their protein fold repertoires therefore offers a first step toward understanding viral evolution beyond sequence similarity^3^.

Predicting protein structures for the vast number of extant viruses at the scale required for systematic analysis remains computationally prohibitive. The largest collections of precomputed viral protein structures contain only a few million entries (reviewed in ref.^4^), whereas metagenomic virus databases can contain hundreds of millions of protein sequences^5^.

Protein language models offer a computationally efficient route to structural analysis without explicitly predicting atomic coordinates. ProstT5, an encoder-decoder model trained on millions of predicted structures, enables direct translation of protein sequences into Foldseek’s 3Di structural alphabet, a compact representation of tertiary interactions between spatially neighboring residues^6,7^. Because 3Di encodes structure as a linear string rather than a set of coordinates, it remains compatible with the alignment and substitution-model frameworks developed for sequence data. Beyond enabling rapid structural homology searches, 3Di sequences can therefore be integrated into structural phylogenetic workflows, which have shown promise in resolving relationships among highly divergent proteins^8^.

However, ProstT5 was trained primarily on structures from the AlphaFold Protein Structure Database, with limited representation of viral proteins. Phold demonstrated the utility of ProstT5-derived 3Di sequences for bacteriophage annotation and explored virus-specific fine-tuning, but the modest accuracy gains did not justify the substantial computational overhead, leading the authors to retain the original model^9^. These efforts highlight the need for more accurate and computationally efficient sequence-to-3Di inference, particularly to enable structural phylogenetic analysis of highly divergent viruses.

Here, we introduce ESM3Di, a modular framework of fine-tuning ESM protein language models with specialized protein sequence-structure dataset. Built on this framework, we fine-tuned ESM++^10^ with quality viral structures from BFVD^11^. Our package features training logic for unsupervised learning on amino acid sequences and supervised learning on 3Di sequences for fast and accurate inference of 3Di sequences for custom structure sets (Fig. 1a, Supplementary Fig. 1; detailed in Methods). It also features downstream phylogenetic analysis with FoldTree, allowing end-to-end analysis from viral sequences to structural phylogeny. We evaluated its performance in viral protein space against the current state-of-the-art ProstT5, with several benchmark tasks and viral phylogenetics tasks with empirical and metagenomic cases.

**Figure 1.**
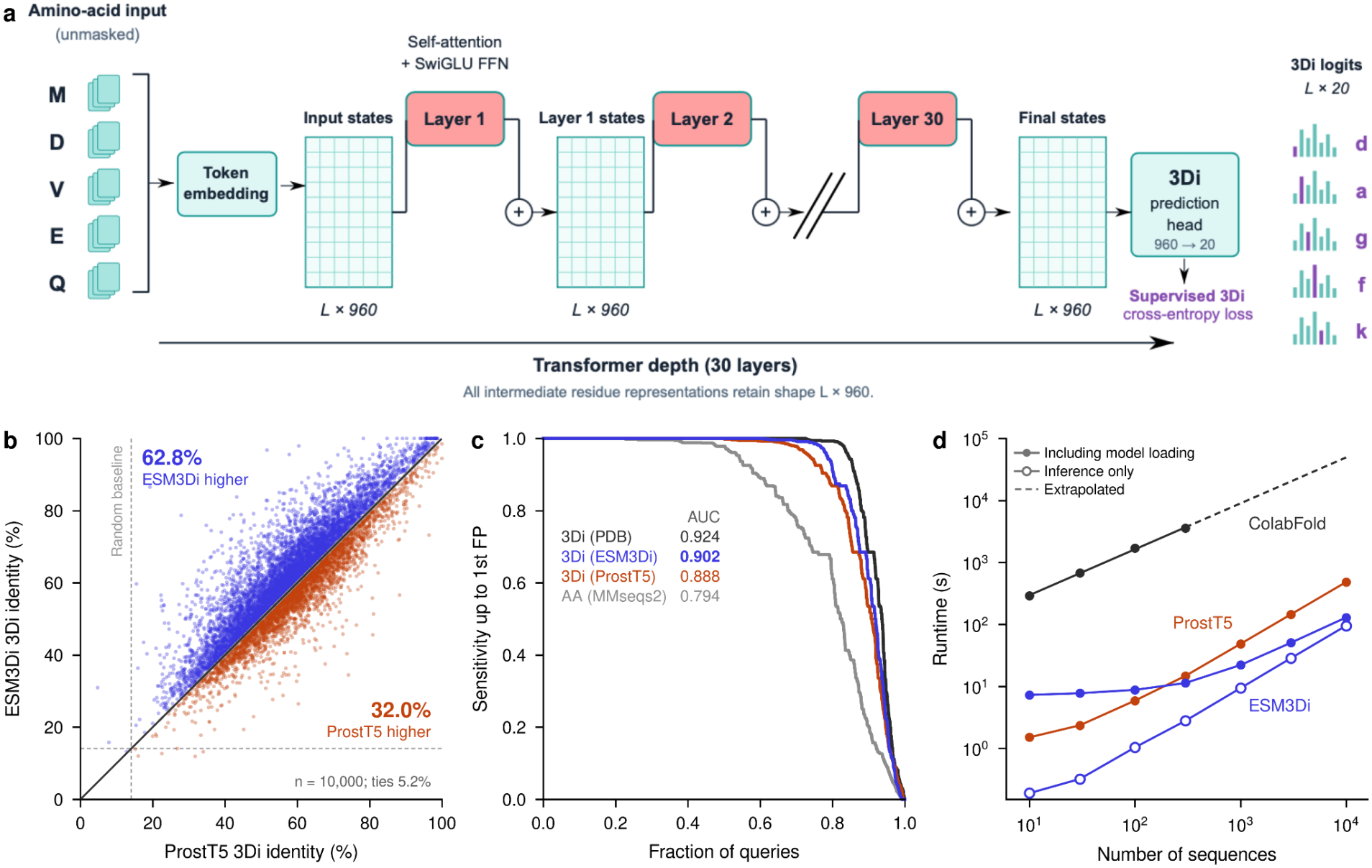
ESM3Di architecture and benchmarks. **a** ESM3Di model architecture. **b** The 3Di sequences inferred by ESM3Di are more consistent with AlphaFold3-derived 3Di sequences than ProstT5-inferred ones (MetaVR subset). **c** ESM3Di enables viral protein domain homology search at a performance closer to experimental structure-derived search than previous approaches, based on SCOPe family-level classification. **d** Runtime analysis on one A100 GPU shows ESM3Di runs more than two orders of magnitude faster than ColabFold at 300 sequences, and 3.7-fold faster than ProstT5 at 10,000 sequences.

The first benchmark evaluates the quality of Foldseek alignments generated from language model-predicted 3Di sequences against those derived from AlphaFold3 structures of MetaVR^5^ cluster representatives (Fig. 1b, Supplementary Fig. 2a,b). The second evaluates the specificity of structural homology detection using SCOPe dataset^12^, by assigning viral proteins with crystal structures to their known fold families (Fig. 1c, Supplementary Fig. 2c). In both benchmarks, ESM3Di outperformed ProstT5.

**Figure 2.**
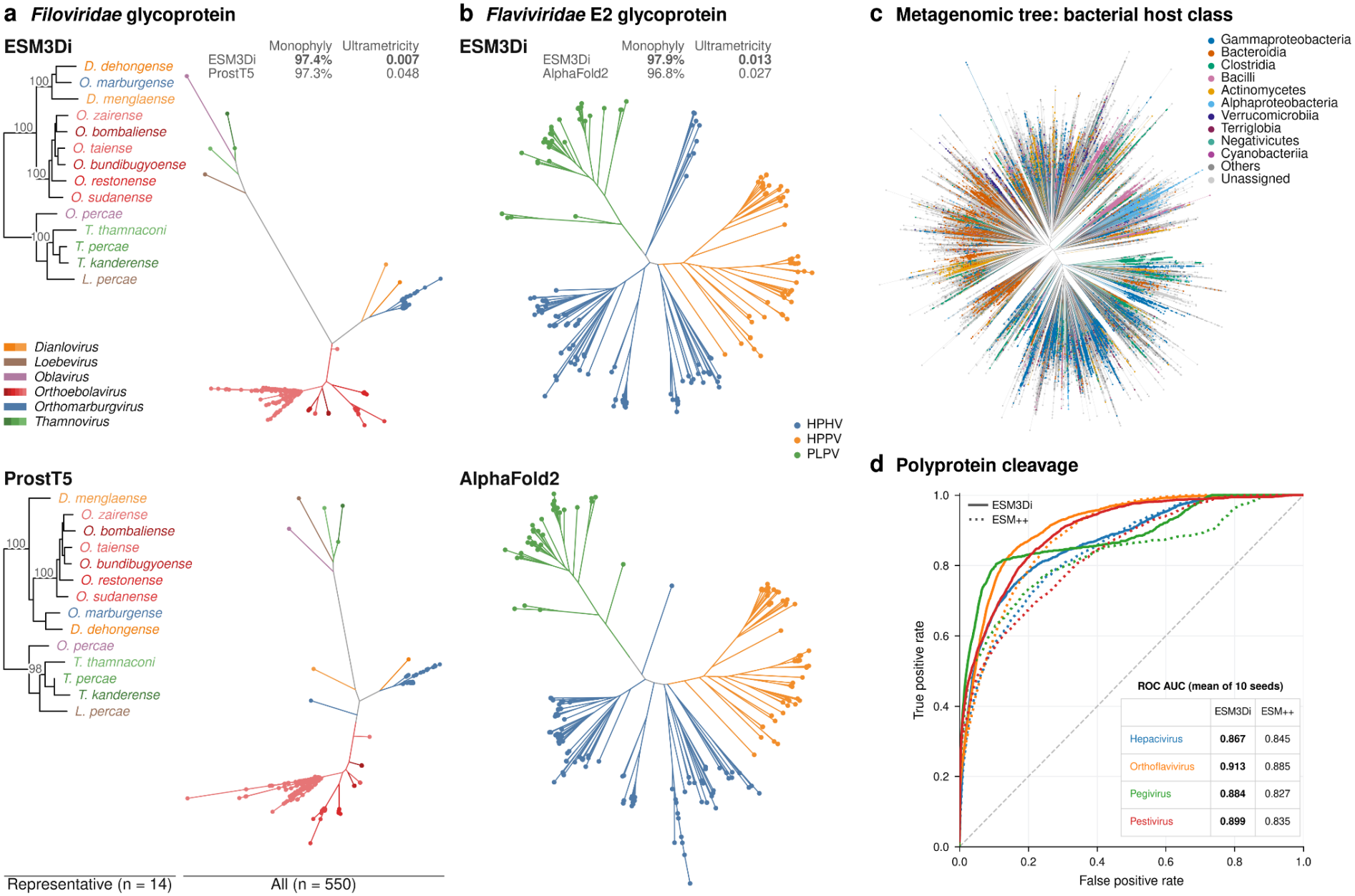
ESM3Di improves viral structural phylogenetics and polyprotein cut-site prediction. **a** *Filoviridae* glycoprotein structural trees from ESM3Di and ProstT5, from one sequence per species (left) and all 550 unique sequences (right). ESM3Di reconstructs more accurate species trees when compared to ProstT5. **b** *Flaviviridae* E2 glycoprotein structural trees from ESM3Di and AlphaFold2. ESM3Di reproduces structural trees comparable to the approach presented in ref.^18^, while bypassing the expensive folding step. In **a** and **b**, tables give monophyly (higher is better) and ultrametricity (lower is better; see Methods). **c** Structural tree of a metagenomic viral protein cluster with 124,949 leaves, colored by the class of the bacterial host. **d** Cut-site prediction in *Amarillovirales* polyproteins from frozen per-residue embeddings of ESM3Di (solid) and of the unmodified ESM++ backbone (dotted), showing ESM3Di improves accuracy of cut-site predictions in all 4 genera.

We next compared 3Di generation throughput of ESM3Di ProstT5, and ColabFold^13^ on random subsets of viral Swiss-Prot entries (Fig. 1d). Model loading included, ESM3Di was 3.7-fold faster than ProstT5 at 10,000 sequences and well over two orders of magnitude faster than ColabFold at 300 sequences. Model loading dominates ESM3Di’s runtime on small inputs; for inference alone, its margin over ProstT5 is ∼5-fold and widens with sequence length (Supplementary Fig. 3). Extrapolating runtimes, converting the entire protein content of MetaVR (∼24 million sequences) to 3Di would only take ∼90 A100 GPU-hours, demonstrating the scalability of ESM3Di to metagenomic datasets.

The improved viral fold representations produced by ESM3Di enable large-scale structural searches and comparisons within the Foldseek ecosystem. FoldTree, which incorporates structural information into phylogenetic reconstruction, has been shown to yield more plausible tree topologies than sequence-only approaches at greater evolutionary distances^8,14^. Structural phylogenetics is particularly relevant to viruses, as homologous proteins can retain similar folds even when amino acid sequence identity falls below the twilight zone^4,15^. Structure-informed alignments therefore offer an alternative where sequence-based phylogenetic inference becomes unreliable. To demonstrate applicability across scales, we reconstructed three sets of viral phylogenies (Fig. 2). For the first two, we used FoldTree with 3Di sequences, generated from AlphaFold structures using Foldseek, or from sequences using either ESM3Di or ProstT5. For the third, we combined FoldMason^16^ with FastTree^17^ to demonstrate ultra-scalable structural phylogenetic inference from thousands of metagenomic viral sequences.

First, we reconstructed a structure-informed phylogeny of *Filoviridae* glycoproteins. Although ESM3Di and ProstT5 achieved comparable species-level monophyly, the ESM3Di-based had clearer species delineation (Fig. 2a). We observed consistent results from the subset of sequences with low ambiguity (Supplementary Fig. 4). Next, we revisited the glycoprotein diversity of *Flaviviridae*^18^. Using ESM3Di, we reconstructed the structural phylogeny of E2 glycoproteins from *Hepacivirus* and *Pestivirus* with quality comparable to the previously reported approach, while bypassing computationally intensive protein structure prediction (Fig. 2b). Similar results were obtained for E1 glycoproteins and E glycoproteins from *Orthoflavivirus* and *Pegivirus* (Supplementary Fig. 5). The reported scores were consistent across jackknife analyses for all trees (Supplementary Fig. 6). Both datasets include highly divergent sequences with median pairwise identities of 16–20% within *Flaviviridae* and 17% between *Filoviridae* genera (Supplementary Table 1), highlighting the potential of predicted structural representations for phylogenetic inference where sequence-based approaches are less reliable.

To demonstrate the metagenomic-scale applicability of ESM3Di, we reconstructed structural phylogenies of viral metagenomic datasets comprising over 100,000 sequences. The first tree covered the largest MetaVR sequence cluster, with bacterial host classes mapped onto its phylogeny (Fig. 2c). The second tree combined 63 sequence-based MetaVR clusters whose representatives showed structural homology despite a mean pairwise sequence identity of just 15.15%, with 10 most prominent clusters annotated onto the tree (Supplementary Fig. 7). Together, these analyses demonstrate the feasibility of extending structural phylogenetic reconstruction to metagenomic-scale viral datasets using ESM3Di.

With the result that ESM3Di had a more informative internal representation of viral folds, we can also design tools that make use of the embeddings the transformer feeds into the 3Di prediction step. Using a manually curated set of *Amarillovirales* polyproteins and their associated cleavage sites, we were able to train a polyprotein cutting classifier which can separate these sequences into the cleaved end products by predicting cut sites. This polyprotein processing with proteases is a step necessary for viral replication and is often dictated by the structural architecture of the protein domains on the initially translated sequence. Our cut site prediction tool performs well even on evolutionarily distant held out clades in our benchmarking (Fig. 2d). As our dataset of cleavage sites expands further to other viral clades, we will continue making updates to this module publicly available to all end users, distributed through the Pathogen Data Network (https://pathogendatanetwork.org).

We are delighted to see the virology community making ample use of the Foldtree pipeline which pushes back the barrier of the twilight zone to derive phylogenies. Here, using fine-tuned protein LLMs, we propose to remove another barrier to the feasibility of large scale structural phylogenetics on viral data: the computational power required to fold proteins. By building a high speed bridge to this relatively poorly described subset of the fold universe, we aim to shed light on many longstanding questions regarding the independent emergence of viral clades, viral functional and proteomic repertoires and the global viral taxonomy among others. We hope virologists and other researchers interested in exploring dark foldome and poorly characterized organisms through their structural repertoire will benefit from this targeted pLLM approach.

## Methods

### ESM3Di model fine-tuning

To fine tune ESM++, we used low-rank adapters (LoRA) to transfer the learned protein representations to the residue-level structural prediction task (Supplementary Fig. 1). LoRA adapters were inserted into the transformer attention and feed-forward modules with rank 16, scaling factor 32, and dropout 0.01, while the pretrained backbone weights remained frozen apart from the adapter updates. A CNN discrete prediction head was trained jointly on top of the adapted backbone for the supervised training run to predict 3Di tokens. The model was trained on the entire BFVD version 2023_02_v2 for 5 epochs using AdamW optimizer (learning rate 2×10^−4^, weight decay 0.01) with a cosine learning rate schedule and 1% warmup. We used a batch size of 8 with gradient accumulation over 2 steps (effective batch size 16), mixed-precision (FP16) training, and multi-GPU parallelization via DataParallel. Positions with low structural confidence (pLDDT) were masked with ‘X’ in the 3Di sequences and excluded from loss computation. Cross-entropy loss was computed per residue over the 20-class 3Di vocabulary.

For sequences longer than the model’s input limit, we split the sequence into contiguous windows of up to 1,024 tokens (typically 1,022 residues), with a 128-residue overlap. Predictions for residues appearing in multiple windows are averaged and mapped back to the original sequence, yielding one prediction per residue without truncation. Residues in distant windows are not jointly contextualized.

Training was implemented on a workstation. The workstation is a dual-socket system with two Intel Xeon Silver 4110 processors (16 physical cores; 32 logical CPUs at 2.10 GHz) and 256 GB RAM. It ran 64-bit Linux Mint 21.2 and has two NVIDIA RTX PRO 4000 Blackwell GPUs. Models were trained with PyTorch 2.12.0+cu126 (CUDA 12.6) using the Hugging Face Transformers 4.48.1, PEFT 0.13.2, and Accelerate 1.12.0. Model checkpoints were saved after each epoch.

### Polyprotein dataset construction

Cleavage annotations for *Orthoflaviviridae* polyproteins were produced with a semi-automated polyprotein splitting pipeline organized at the genus level. Reference genomes were taken from the ICTV Virus Metadata Resource (MSL40), from which 148 polyprotein-encoding genomes were selected. Polyproteins were cleaved computationally into mature products using curated reference annotations from ViralZone, UniProtKB, GenBank and the literature. Within each genus, these annotations were propagated by multiple sequence alignment of the polyproteins to an annotated reference, the cleavage positions being transferred through the alignment. This yielded 112 annotated polyprotein records across four *Amarillovirales* genera (*Hepacivirus, Orthoflavivirus, Pegivirus, Pestivirus*), encoding 1,452 products and 1,340 cleavage sites. Each product was released with its taxonomy, name and sequence (https://viralzone.expasy.org/resources/Poly/Flaviviridae_viewer.html).

### Polyprotein cutting classifier

Per-residue features were extracted from a frozen ESM++ or ESM3Di model in 1,024-token windows with 128-residue overlap. Features were standardized per dimension using the mean and standard deviation of the training fold, which was also applied to the hel-out-fold. The classifier is a two-layer MLP (hidden 256, intermediate 128, ReLU, input dropout 0.10, hidden dropout 0.45, linear output with sigmoid at inference). Training used AdamW optimization with learning rate 1e-3 and weight decay 3e-4. The loss function used was binary cross-entropy with logits using a positive-class weight of inversely proportional to the ratio of cut sites to normal sites to address the strong class imbalance. Hyperparameters were fixed in advance and were not selected on any held-out fold.

Performance was assessed by leave-one-genus-out over the four genera, splitting whole sequences, with ten training seeds; reported values are means ± s.d. To test whether viral fine-tuning improves the representation, the identical pipeline (same sequences, labels, splits, architecture, hyperparameters and seeds) was run on frozen embeddings from the unmodified ESM++ backbone at the same revision, the only difference being the input features. Besides ROC AUC and average precision, we report tolerance-window average precision, in which every residue within ±2 or ±5 of an annotated site counts as positive, and top-10 site recovery, the fraction of annotated sites matched one-to-one within ±5 residues by the ten highest-scoring peaks per protein (non-maximum suppression radius 5, Supplementary Table 2).

### 3Di inference evaluation metrics

All evaluation metrics (listed below) and visualizations were generated using scikit-learn for classification reports and confusion matrices, with results exported to CSV for downstream analysis.

#### Per-residue accuracy

Percentage of correctly predicted 3Di tokens across all residues, excluding masked positions (pLDDT < threshold).

#### Mean per-sequence accuracy

Average of per-sequence accuracies, computed as correct predictions divided by sequence length for each protein.

#### Per-class metrics

Precision, recall, and F1-score for each of the 20 3Di structural alphabet classes, visualized via confusion matrices.

#### Baseline comparison

The fine-tuned model was compared against ProstT5^6^, a foundation model for structure-sequence translation, executed via the Foldseek v10.941cd33 (GPU-accelerated, `--prostt5-model`). Both models were evaluated on identical test sequences.

### 3Di representation benchmark

The subset of the MetaVR dataset with AlphaFold3 predicted structures comprised 748,927 viral proteins, from which we randomly sampled 10,000. For each protein, we generated three 3Di representations: (i) *AF3*, derived directly from the predicted structure using Foldseek; (ii) *ProstT5* and (iii) *ESM3Di*, each predicted from the amino acid sequence. As a random baseline, we generated 3Di sequences of the same length by sampling states according to their frequencies in BFVD. We compared each representation with the AF3 representation of the same protein in two ways. First, 3Di sequence identity: the fraction of positions with identical 3Di states over the full protein length, without alignment. Second, Foldseek alignment bitscore, from pairwise Foldseek alignments.

### SCOPe domain classification benchmark

We reproduced the benchmarking procedure used in the Foldseek and ProstT5 studies using the SCOPe v2.08 dataset^12^. We first extracted the viral subset of SCOPe by selecting entries with the taxonomic annotation *Viruses*, resulting in 15,966 domains. We then constructed three Foldseek databases: (i) *Foldseek*, generated directly from the experimental protein structures; (ii) *ESM3Di*, generated using 3Di sequences predicted by ESM3Di; and (iii) *ProstT5*, generated using 3Di sequences predicted by ProstT5. All-versus-all Foldseek searches were performed independently against each database. For comparison, we also performed all-versus-all amino acid sequence searches using MMseqs2. For each query, search hits were ranked by alignment score, and sensitivity was calculated as the fraction of true positives recovered before the first false positive, based on SCOPe domain classifications at the family, superfamily, and fold levels. Per-query sensitivities were plotted as cumulative curves, and the area under the curve (AUC) was calculated for each method and classification level.

### 3Di inference time benchmark

We benchmarked runtime on reviewed viral proteins from UniProtKB/Swiss-Prot, restricted to sequences of 50-1,000 residues (n=15,751). Runtime was measured on nested random subsets of 10 to 10,000 sequences, which had similar length distributions. ColabFold was run up to 300 sequences. For the two language models, the effect of sequence length on runtime was assessed on ten length bins centered on 100, 200, …, 1,000 residues (512 sequences per bin, drawn from 32 distinct sequences). All methods were run on a single NVIDIA A100 (40 GB) GPU with 8 cores of an AMD EPYC 7402 CPU and 32 GB RAM. ESM3Di (batch size 8) was timed both end to end, through its command-line interface including model loading (∼7 s), and for inference only, through its Python API with the model already loaded. ProstT5 was run through its optimized native implementation in Foldseek (`createdb -–prostt5-model`); because this is only available as a command-line call, it was timed end to end, with a start-up overhead of ∼1 s. ColabFold was run without MSAs (single-sequence mode, one model, three recycles) followed by 3Di conversion with Foldseek. Language-model measurements were repeated six times, with the first run discarded as warm-up; the exception was ESM3Di runs with model loading time included, which was repeated five times with all runs retained. ColabFold measurements were repeated twice. Runtimes for MetaVR (∼24 million sequences) were extrapolated from linear fits of runtime against sequence number for the language models and from a power-law fit for ColabFold.

### *Filoviridae* structural tree reconstruction

We retrieved 2,869 glycoprotein sequences from the family Filoviridae from the NCBI database, representing 6 genera and 14 species (full list available in https://doi.org/10.5281/zenodo.24082798). Identical sequences were collapsed, leaving 550 unique sequences. We constructed two Foldseek databases using 3Di sequences predicted by ESM3Di and ProstT5, respectively. Structural phylogenetic trees were then reconstructed from each database following the FoldTree methodology^8^. In detail, we performed all-versus-all Foldseek alignments to generate a complete pairwise fractional sequence identity (fident) matrix. The resulting matrix was then used to reconstruct neighbor-joining trees with QuickTree^19^), followed by rooting using the minimum ancestor deviation (MAD) method^20^. To assess the taxonomic consistency of the resulting rooted trees, we calculated the proportion of monophyletic internal nodes, whose descendant tips were exclusively assigned to the same species. Ultrametricity was measured as the variance of normalized root-to-tip distances in the MAD-rooted tree, as described in ref.^8^. We repeated the reconstruction without sequences with more than 5% unknown residues (X), which left 417 unique sequences and all species (Supplementary Fig. 4).

To compare relationships between genera, we also reconstructed trees of one representative sequence per species (n = 14). Representatives had at most 5% X, preferring sequences without X and then the length closest to the species median. A genus relationship established in the literature counted as recovered if its genera formed one side of a bipartition, regardless of rooting. Robustness to the choice of representatives was assessed by rebuilding the 3Di trees for 50 random choices of representatives. For display in Fig. 2a, these trees were rooted between the mammalian filoviruses and the remaining genera.

### *Flaviviridae* structural tree reconstruction

We obtained the E, E1, and E2 glycoprotein datasets described by ref.^18^, including protein sequences, structures, and viral group annotations (e.g., HPHV for Hepaci-Pegi *Hepacivirus*). We reconstructed separate structural trees for the E, E1, and E2 glycoproteins using FoldTree, with the identical method described in the section “*Filoviridae* structural tree reconstruction”, from 3Di sequences predicted by ESM3Di and from 3Di derived with Foldseek from the predicted structures of the dataset (AlphaFold2, and ESMFold for 51 of the 247 E structures). Sequences without a viral group annotation were excluded before tree building, leaving 236 E, 189 E1 and 188 E2 sequences. For each tree, we assessed taxonomic consistency by calculating the proportion of internal nodes whose descendant tips shared identical viral group annotations. Ultrametricity was measured as described in the previous section. To assess robustness to the choice of sequences, we performed a paired jackknife: in each of 100 replicates per glycoprotein, a random 20% of the sequences was removed and trees for both methods were rebuilt from the same remaining sequences (Supplementary Fig. 6).

### Metagenomic-scale structural tree reconstruction

We assembled two large-scale datasets of putatively homologous viral proteins from MetaVR^5^, each comprising more than 100,000 sequences. For the first dataset, we selected the largest sequence-based cluster in MetaVR, IMGVR_PC_000000001, comprising 124,949 protein sequences. For the second dataset, we clustered the AlphaFold 3-predicted structures of representatives from MetaVR sequence-based clusters using Foldseek with default parameters, except for a minimum coverage threshold of 0.8 (`-c 0.8`). We selected the structural cluster represented by IMGVR_PC_000377566, which comprised 63 structures representing distinct sequence-based clusters (listed in https://doi.org/10.5281/zenodo.24082798). We then retrieved all member sequences from these 63 sequence-based clusters, yielding a total of 127,135 proteins.

Multiple sequence alignments were generated from Foldseek databases containing amino acid and 3Di sequences using FoldMason release 4.dd3c235^16^. FoldMason was run with `structuremsa --fast 1 --refine-iters 0`, disabling residue neighborhood scoring and additional alignment refinement. The resulting amino acid alignment was used to infer an unrooted phylogenetic tree with FastTreeMP v2.2.0^17^ using `-fastest -noml -spr 0 -nosupport`. This configuration performs accelerated heuristic neighbor joining followed by minimum-evolution nearest-neighbor interchange (NNI) refinement, without subtree-prune-regraft moves, maximum-likelihood optimization, or local support estimation.

## Code availability

ESM3Di is freely available as an open-source software package under the MIT License at https://github.com/DessimozLab/ESM3di. The scripts used for benchmarking and downstream analyses are also provided in the same repository.

## Data availability

The underlying data used to generate the results presented in this study are deposited in Zenodo at https://doi.org/10.5281/zenodo.24082798 under the CC BY 4.0 license.

## Acknowledgments

The authors thank the participants of the NIAID-BRC AI Codeathon for Infectious Disease Research for discussions that helped inspire and shape this work.

