## Supplementary material for "Protein language model enables metagenomic-scale reconstruction of viral structural evolution"

[*]These authors contributed equally. [†]Joint senior authorship. [‡]Correspondence: david.moi@unil.ch, dongwook.kim@unil.ch


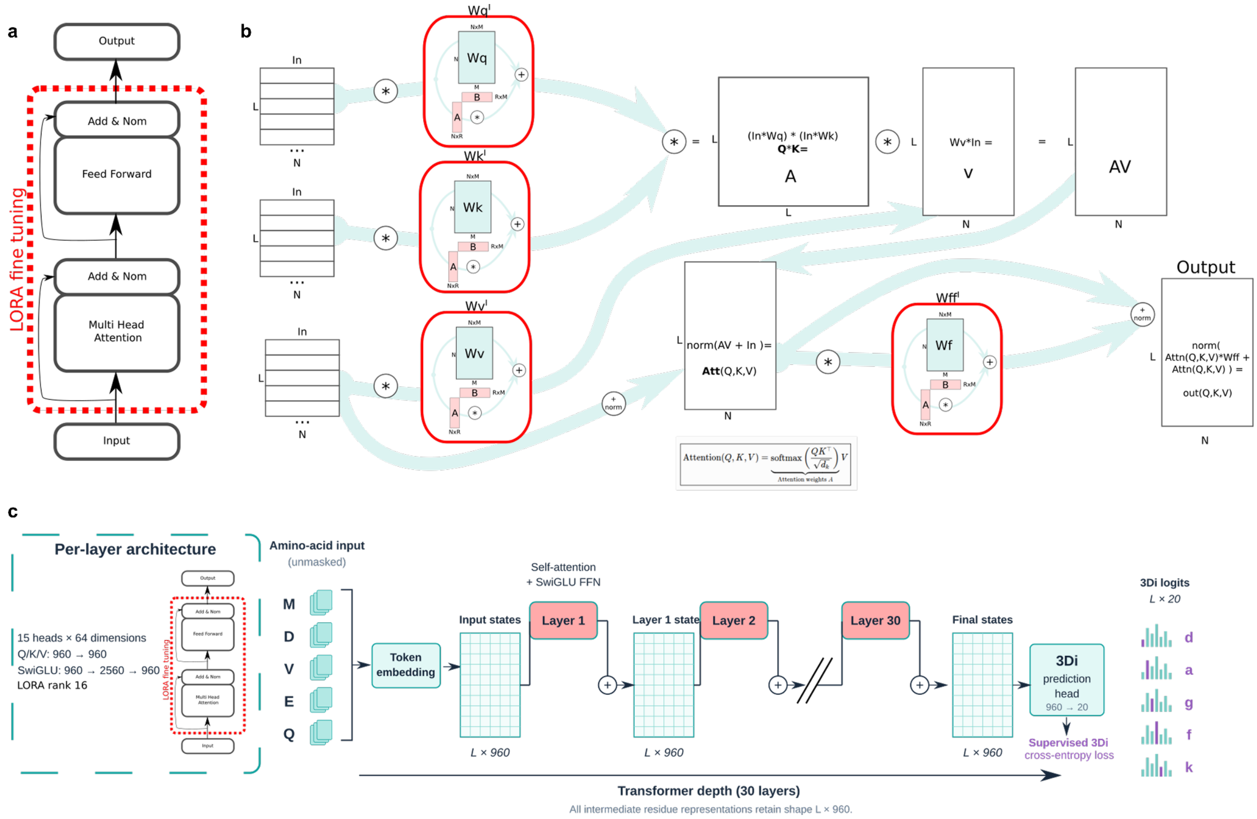


**Supplementary Fig. 1 | LORA explanatory diagram. a**; simplified transformer encoder layer can be thought of as a first part composed of multi head attention followed by a feed forward network block. This allows all of the positions of the input to serve as context for the formulation of the output. **b**; LORA matrices are shown alongside the fixed weight matrices in a simplified schematic of a transformer encoder layer. Activation functions are not shown and the diagram shows the simplest version of self attention with just one attention head. The LORA matrices ( shown in red ) are created by multiplying two lower rank matrices of rank R. They are added to the weight matrices ( shown in blue ) before multiplication with the data matrices ( shown in white ). The feed forward block is shown as a single layer in this diagram for the sake of simplicity. Blue arrows show the flow of input data through the transformer encoder layer through successive matrix multiplications. The only model weights being updated during LORA training are the low rank red matrices which contain fewer parameters than the blue model weight matrices. This allows for fine tuning large models such as ESMc on consumer hardware. **c.** The overall architecture of the small ESM++ model we trained to output 3di tokens is shown. We applied LORA fine tuning to all 30 transformer encoder layers. The training was set up as a supervised learning problem where each position had to be classified as its alphafold-derived 3di token.

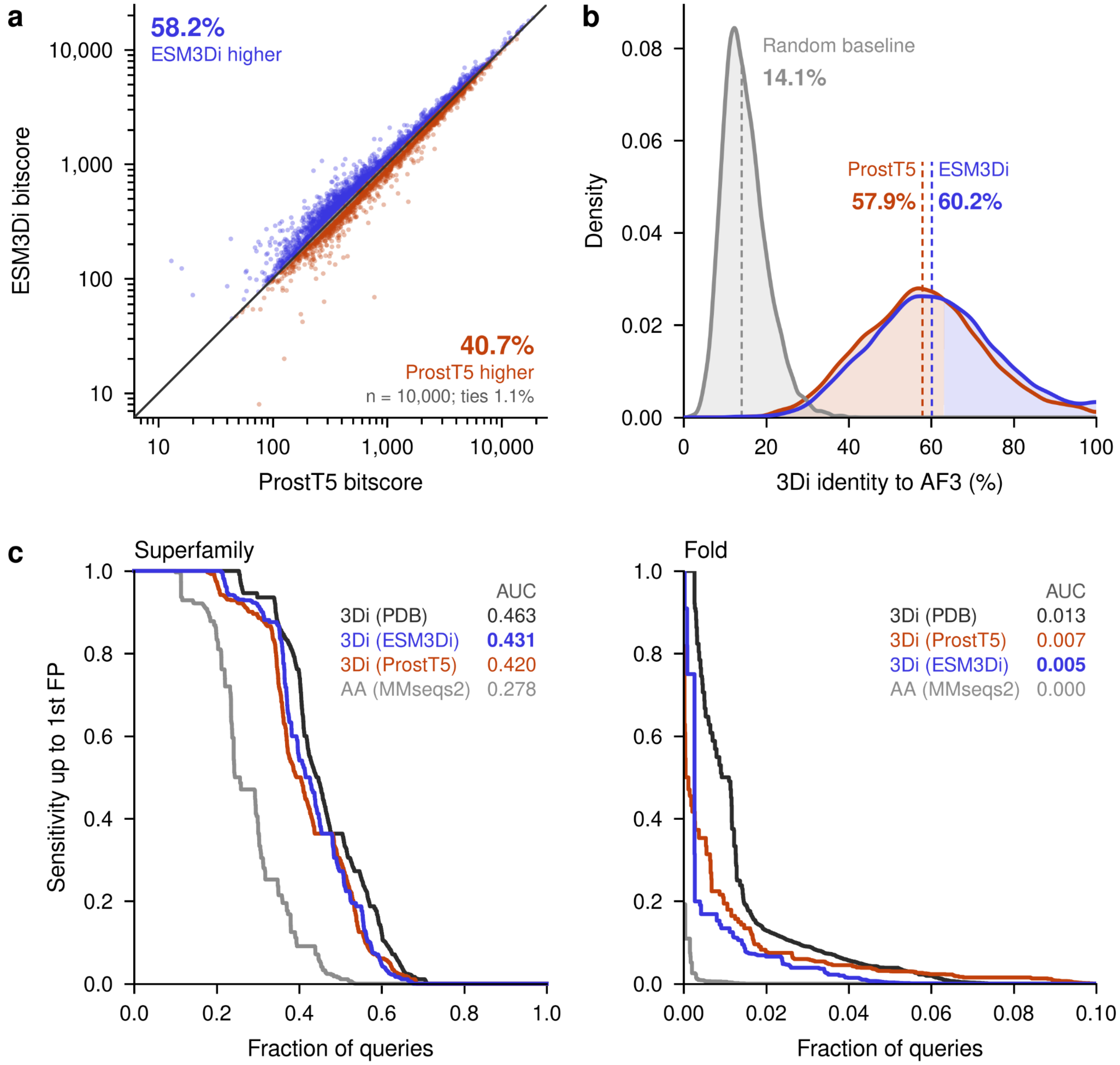


**Supplementary Fig. 2 | Additional 3Di and SCOPe benchmarks.** **a**; Foldseek alignment bitscores of ESM3Di vs. ProstT5 predictions against AlphaFold3-derived 3Di (MetaVR subset, n=10,000). **b**; Distributions of 3Di identity to AlphaFold3-derived 3Di for ESM3di, ProstT5 and the random baseline; dashed lines show medians. **c**; Sensitivity up to the first false positive at SCOPe superfamily (left) and fold (right) level (viral subset; Foldseek: experimental structures).

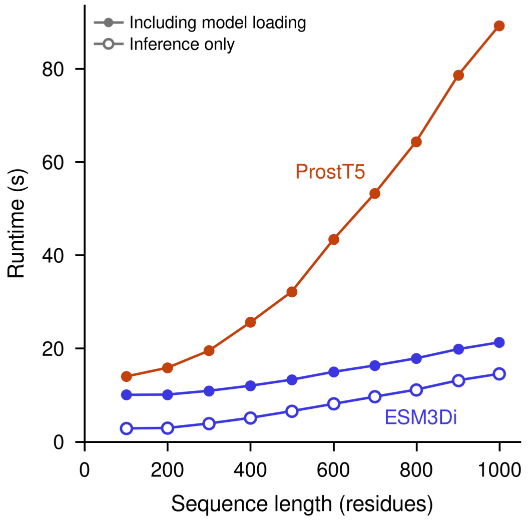


**Supplementary Fig. 3 | Runtime as a function of sequence length.** Runtime of ESM3Di and ProstT5 on one A100 GPU across ten sequence-length bins from approximately 100 to 1,000 residues. Each bin contains 32 viral Swiss-Prot proteins, each repeated 16 times (512 sequences per run). Filled markers: end to end, including model loading. Open markers: inference only, with the model already loaded (measured for ESM3Di only). Points show the mean of five repetitions after a warm-up run.

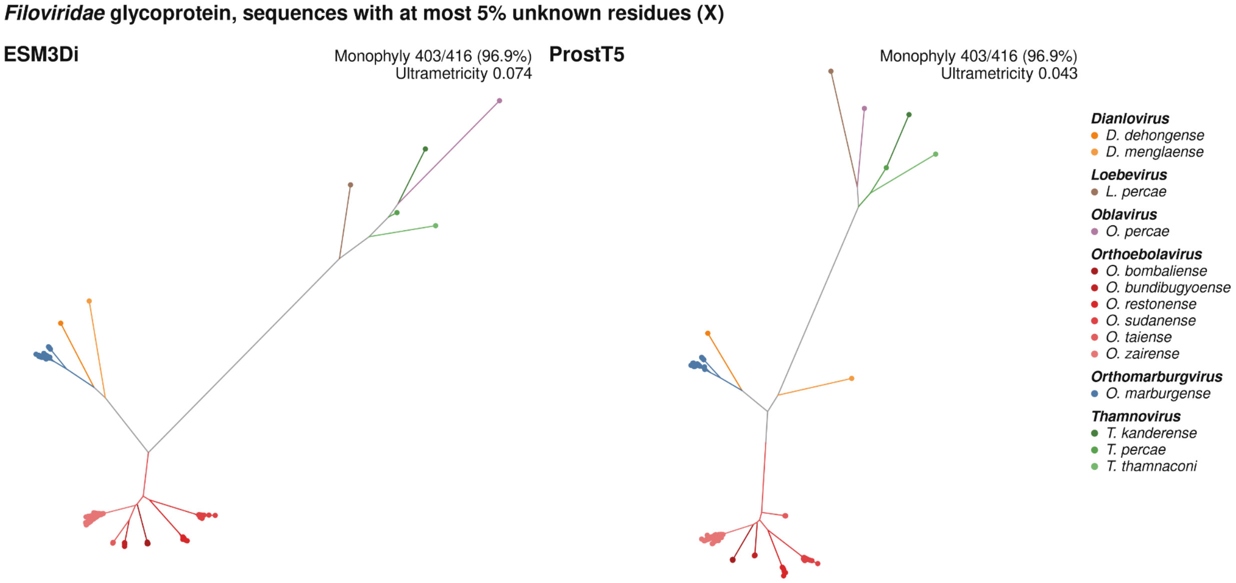


**Supplementary Fig. 4 | *Filoviridae* glycoprotein (GP) trees without X-rich sequences.** Trees from ESM3Di (left) and ProstT5 (right) 3Di of the 417 of 550 unique GP sequences with at most 5% unknown residues (X), colored by species as shades of one hue per genus. The two trees share one scale. Monophyly as in Fig. 2.

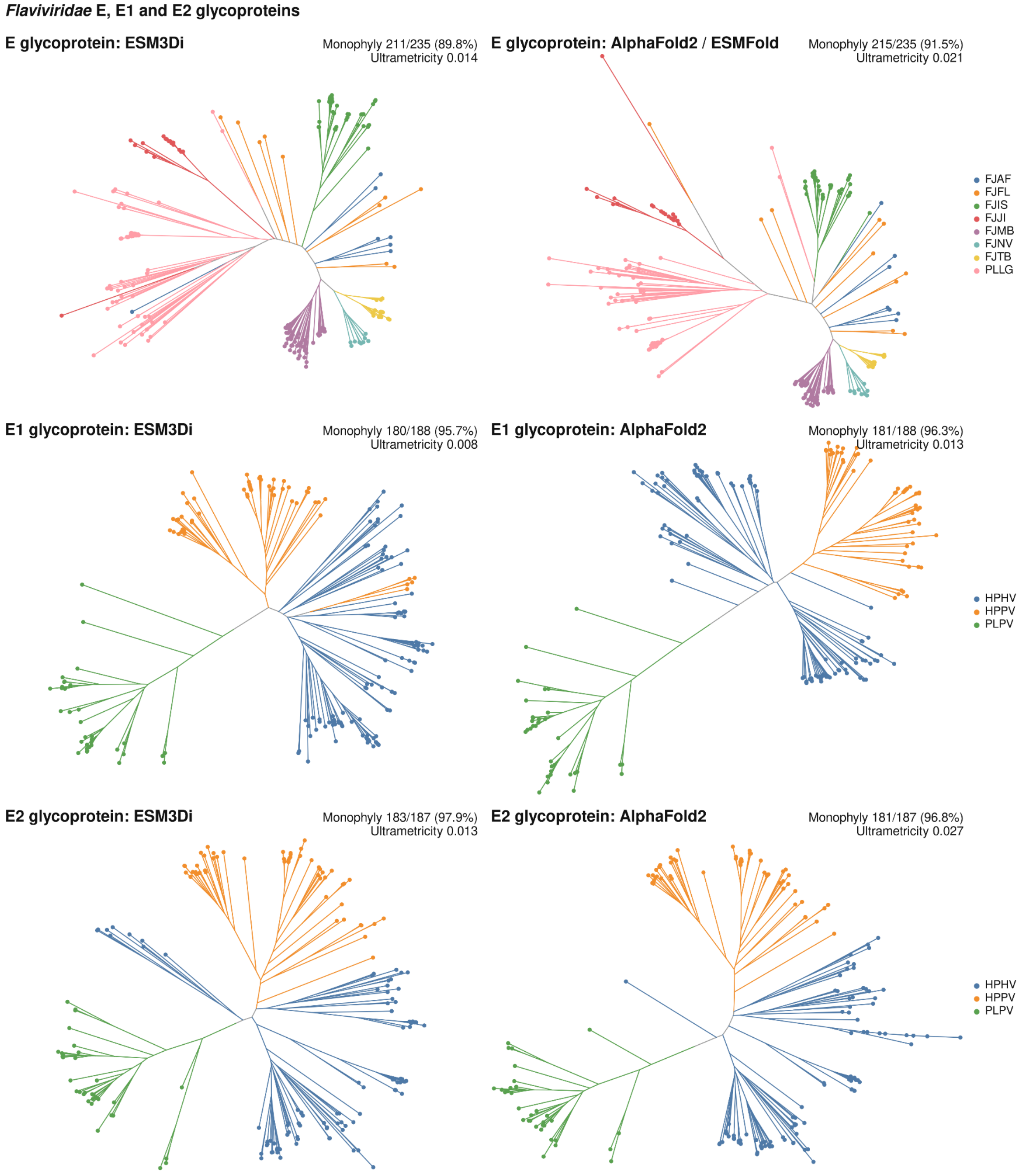


**Supplementary Fig. 5 | *Flaviviridae* glycoprotein trees**. E, E1 and E2 glycoprotein trees from ESM3Di 3Di (left) and 3Di of predicted structures (right; AlphaFold2, and ESMFold for 51 of the 247 E structures), colored by the viral groups of Mifsud et al. One scale per row. Sequences without a group were excluded before tree building, as in Fig. 2b; scores as in Fig. 2. Robustness of these scores is given in Supplementary Fig. 6.

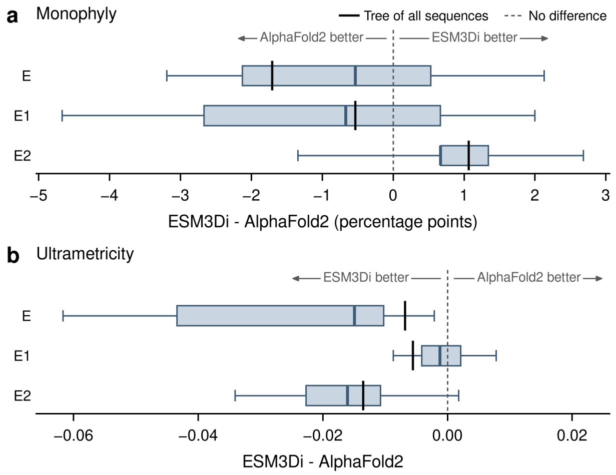



**Supplementary Fig. 6 | Jackknife of the *Flaviviridae* glycoprotein trees.** How far the comparison between ESM3Di and AlphaFold2 3Di trees depends on the sequences chosen. In each of 100 replicates a random 20% of the sequences was removed and trees were built for both methods from the same sequences, so every replicate gives a paired difference and the effect of the sequence choice largely cancels. Each box is the distribution of those 100 differences, ESM3Di minus AlphaFold2: the box spans the interquartile range, the line in it is the median and the whiskers reach the 2.5th and 97.5th percentiles, covering 95% of the replicates. The taller black line is the same difference between the trees of all sequences, the trees of Fig. 2b and Supplementary Fig. 5, where the scores themselves are given. **a**, Monophyly, as in Fig. 2: a difference right of the dashed line favours ESM3Di. **b**, Ultrametricity, as in Fig. 2 (Methods): a difference left of the dashed line favours ESM3Di, since a lower value is more ultrametric. Sequences without a group were excluded before tree building, as in Fig. 2b. None of the differences between the trees of all sequences is statistically significant (delete-d jackknife z-test, all $p > 0.5$, Holm-corrected for six tests). ESM3Di and AlphaFold2 trees are therefore statistically indistinguishable in both monophyly and ultrametricity on these data.

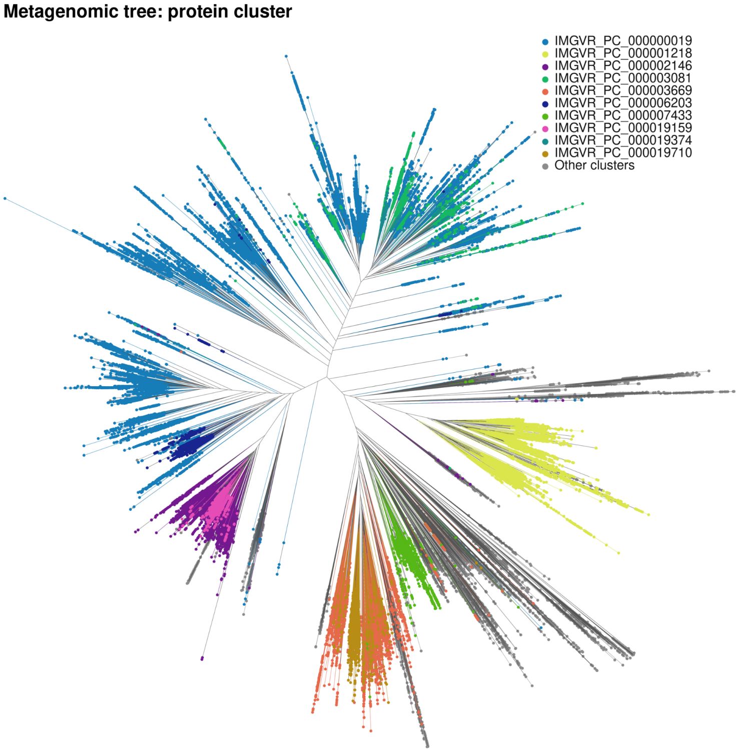



**Supplementary Fig. 7 | Metagenomic tree of MetaVR sequence clusters with structural homology.** The tree visualizes the structural relationships among 127,135 viral proteins from 63 MetaVR sequence-based clusters, whose representatives were grouped into a single structural cluster by Foldseek. Branches are colored according to their originating sequence-based clusters, with the 10 most largest clusters shown in distinct colors, and the remaining 53 clusters shown in grey.

**Supplementary Table 1 | Pairwise amino-acid sequence identities of the *Filoviridae* and *Flaviviridae* datasets.** Each row summarises all pairwise identities within one set of sequences. Sequences of each set were aligned with MAFFT (v7.525, `--auto`, single thread), and identity was computed for every pair as the percentage of alignment columns at which both sequences carry a residue and the residues match. *Flaviviridae* rows cover the E, E1 and E2 glycoprotein datasets used for the trees in Fig. 2b and Supplementary Fig. 5. *Filoviridae* rows cover the GP dataset of Fig. 2a: "representatives" are the 14 species representatives used for the species trees, split into pairs from different genera and pairs from the same genus; "all" are the 550 deduplicated GP sequences, split by whether a pair comes from the same species, from different species of one genus, or from different genera. The last column gives the share of pairs below 35% identity, the upper bound of the twilight zone, below which sequence-based homology inference and alignment become unreliable. Note that the identities among all 550 sequences reflect GenBank sampling effort, which is heavily concentrated on a few outbreak-associated species, rather than the diversity of the family.

| Dataset | Sequences | Pairs | Median identity | Range | Pairs below 35% |
|---|---|---|---|---|---|
| *Flaviviridae* E | 236 | 27,730 | 15.6% | 4–100% | 82.7% |
| *Flaviviridae* E1 | 189 | 17,766 | 20.5% | 6–100% | 88.9% |
| *Flaviviridae* E2 | 188 | 17,578 | 18.4% | 7–100% | 90.5% |
| *Filoviridae* GP, representatives, between genera | 14 | 72 | 16.7% | 10–58% | 94.4% |
| *Filoviridae* GP, representatives, within genus | 14 | 19 | 60.2% | 46–76% | 0% |
| *Filoviridae* GP, all, within species | 550 | 89,751 | 93.3% | 24–100% | 0.4% |
| *Filoviridae* GP, all, between species of one genus | 550 | 23,894 | 59.3% | 13–77% | 1.6% |
| *Filoviridae* GP, all, between genera | 550 | 37,330 | 31.1% | 4–60% | 99.3% |

**Supplementary Table 2 | Polyprotein cleavage-site prediction from ESM3Di and ESM++ embeddings.** Per-residue cut-site classification in *Amarillovirales* polyproteins, leave-one-genus-out over the four annotated genera. The same classifier, hyperparameters, splits and seeds were used for both embedding sources; only the input features differ. *n* seq and *n* sites give the size of each held-out fold. Values are means ± s.d. over ten training seeds. AP, average precision at single-residue resolution; AP ±2 and AP ±5, average precision with every residue within that distance of an annotated site counted as positive; top-10, fraction of annotated sites matched one-to-one within ±5 residues by the ten highest-scoring peaks per protein. Cleavage sites make up 0.28% of residues, so chance average precision is ≈0.003.

| Held-out genus | n seq | n sites | Embeddings | ROC AUC | AP | AP ±2 | AP ±5 | top-10 |
| --- | --- | --- | --- | --- | --- | --- | --- | --- |
| *Hepacivirus* | 15 | 148 | ESM3Di | 0.867 ± 0.010 | 0.078 ± 0.015 | 0.106 ± 0.009 | 0.127 ± 0.010 | 0.295 ± 0.028 |
| | | | ESM++ | 0.845 ± 0.011 | 0.054 ± 0.008 | 0.110 ± 0.007 | 0.131 ± 0.007 | 0.286 ± 0.024 |
| *Orthoflavivirus* | 31 | 347 | ESM3Di | 0.913 ± 0.011 | 0.129 ± 0.034 | 0.159 ± 0.027 | 0.200 ± 0.025 | 0.261 ± 0.029 |
| | | | ESM++ | 0.885 ± 0.020 | 0.129 ± 0.031 | 0.116 ± 0.021 | 0.145 ± 0.018 | 0.263 ± 0.030 |
| *Pegivirus* | 21 | 112 | ESM3Di | 0.884 ± 0.010 | 0.112 ± 0.043 | 0.103 ± 0.012 | 0.113 ± 0.011 | 0.577 ± 0.045 |
| | | | ESM++ | 0.827 ± 0.011 | 0.086 ± 0.034 | 0.101 ± 0.018 | 0.106 ± 0.013 | 0.426 ± 0.119 |
| *Pestivirus* | 19 | 193 | ESM3Di | 0.899 ± 0.019 | 0.148 ± 0.048 | 0.142 ± 0.032 | 0.146 ± 0.023 | 0.344 ± 0.040 |
| | | | ESM++ | 0.835 ± 0.017 | 0.165 ± 0.045 | 0.125 ± 0.017 | 0.124 ± 0.010 | 0.316 ± 0.031 |
